# Rose and Lemon Odors Differentially Impact Mortality and Seizure Severity Across Mouse Models of Epilepsy

**DOI:** 10.64898/2026.12.22.776128

**Authors:** Eunyoung Hong, Jackson G Murray, Jayne A Miner, Gabi R Barrocas, Sarah M Mulloy, Flavia Villa, Jiarui Qin, Yana Van den Abbeele, Alyssa A Mitchell, Lavanya Dhavala, Mallie Higgins, Martina Hannaalla, Olivia Nickel, Ragan Huffman, Sydney Thompson, William P Nobis

## Abstract

Over a third of patients with epilepsy are refractory to current anti-seizure medications, drastically increasing their risk of sudden unexpected death in epilepsy (SUDEP). The etiology of SUDEP is unclear; however, postictal central apnea is thought to play a causal role and numerous studies indicate that seizure spread to amygdalar nuclei may contribute to ictal and postictal apneas. Intriguingly, these nuclei receive direct projections from the olfactory bulb and specific odorants potently influence physiological responses by altering signaling in the extended amygdala. Here, we explore the hypothesis that extended exposure to rose odor (2-phenylethanol, 2PE) or lemon odor in the home cage modifies seizure severity and mortality in *Scn1a*+/− Dravet syndrome (DS) and DBA/1J audiogenic seizure (AGS) mice. Chronic lemon exposure significantly increased mortality and seizure severity in DS mice and markedly increased progression to clonic-tonic seizures in AGS mice. In contrast, chronic 2PE exposure did not reduce overall mortality during the exposure period or alter AGS severity compared with vehicle but produced a trend toward lower seizure severity in DS mice and a significant survival interaction across exposure and washout driven by a rapid increase in mortality following 2PE withdrawal. Acute odorant exposure had minimal effect on AGS outcomes, indicating that these phenotypes depend on chronic exposure. Additionally, extended exposure to 2PE and lemon odor differentially impacts seizure-induced c-Fos expression in the bed nucleus of the stria terminalis (BNST), and chronic exposure altered *ex vivo* BNST calcium dynamics. These findings highlight an understudied interaction between olfactory processes and epilepsy and suggest that the extended amygdala may represent an intermediary nucleus in these processes.

## 1. Introduction

Epilepsy is a prevalent neurological disorder that affects over 50 million individuals worldwide [1]. Strikingly, over a third of patients are refractory to current anti-seizure medications, placing them at a high risk for sudden unexpected death in epilepsy (SUDEP) - the leading cause of death in patients with refractory epilepsy. While the precise pathophysiology of SUDEP remains obscure, both clinical observations and preclinical studies implicate postictal deficits in respiratory drive as precipitative. Despite these advancements, precision therapeutics for high-risk patients are lacking. Thus, exploring novel ways to modulate nuclei or circuits involved in SUDEP may indicate promising therapeutic targets.

Interestingly, apnea coincides with seizure spread to the amygdala and electrical stimulation of the amygdala results in post-stimulation apneas in some cases [2–5]. As such, amygdalar nuclei may contribute to seizure-induced respiratory arrest. Animal models confirm this as targeted disruption of the amygdala improves mortality [6,7]. Further, we have shown that inhibiting synaptic transmission in the bed nucleus of the stria terminalis (BNST) improves mortality in an audiogenic seizure model [6]. Collectively, these findings demonstrate that modulating the extended amygdala may positively impact seizure severity or mortality [8].

The olfactory bulb projects directly to the extended amygdala in rodents, suggesting that olfactory stimulation may modulate the extended amygdala [9]. Different odorants can produce contrasting physiological and behavioral effects. For example, lemon inhalation prolongs sleep latency and shortens total sleep duration in rats, whereas exposure to rose odor increases sleep duration [10]. Furthermore, 2-phenylethanol (2PE), a rose-like odorant, has been shown to attenuate stress-induced activation of the predominantly excitatory anterior BNST neurons upstream of hypothalamic corticotropin releasing hormone neurons (CRHN) [11]. These findings suggest that distinct odorants may differentially modulate extended amygdala circuits, potentially influencing seizure outcomes.

To explore this possibility, we examined the effects of chronic odorant exposure on seizures and mortality in two mouse models of seizures. Chronic lemon odor exposure increased seizure severity in both Dravet syndrome (DS) and audiogenic seizure (AGS) mice and increased mortality in DS mice. In contrast, 2PE exposure was associated with a non-significant trend toward reduced seizure severity without a significant reduction in overall mortality, but a significant withdrawal effect indicative of an exposure-dependent effect on survival. Given the involvement of BNST circuitry in odorant-dependent stress responses and our previous demonstration that targeted inhibition of BNST synaptic transmission improves survival following AGSs [6,11], we explored this nucleus and show that prior exposure to these odorants differentially altered seizure-induced c-Fos expression in the BNST. Together, these findings demonstrate that chronic exposure to distinct odorants can produce divergent seizure outcomes and suggest a potential role for extended amygdala circuitry in mediating these effects.

## 2. Materials and methods

### 2.1. Animals

All animal care and experimental procedures were reviewed and approved by the Vanderbilt Institutional Animal Care and Use Committee, and carried out in accordance with the National Institutes of Health Guide for the Care and Use of Laboratory Animals. Mice were group housed in cages containing three to five sex- and age-matched cagemates. Mice were maintained under standard laboratory conditions (14-hour light/10-hour dark cycle) and had access to food and water ad libitum.

Dravet Syndrome (DS) (Scn1a^+/−^) mice were bred in-house and genotyped between postnatal day 14 (P14) and P18. Both DS and WT littermate mice were used in this experiment. For the breeding paradigm, Scn1atm1Kea mice were obtained [12]. The line has been maintained as a coisogenic strain by continuous backcrossing of null heterozygotes to 129 (129.Scn1a ). 129S6/SvEvTac mice (stock #129SVE) were obtained from Taconic (Germantown, NY, USA). For experiments, F1 mice were produced by breeding heterozygous 129.Scn1a+/- mice with wildtype C57BL/6J mice (Jackson Laboratory stock 000664). Mice were ear-tagged and tail-biopsied between postnatal day 14 and 18 (P14-18). At ∼P18, F1 mice were weaned into holding cages containing four to five mice of the same sex and age for experiments.

DBA/1J (DBA) mice were ordered from Jackson Laboratories (#000670) and delivered at P21. For priming of audiogenic seizures (AGS), DBA mice underwent up to 7 days of audiogenic tone exposure (>90 dB for one minute) during their fourth week of age. Mice that exhibited three AGSs that progressed to hindlimb extension were considered to be ‘primed’ and were used for subsequent AGS induction following odorant exposure.

### 2.2. Odorant exposure

Odor preparation**: 2-PE:** 1 mL of 85mM solution | **Lemon extract**: 10 μL of 1:50 dilution of concentrated lemon oil | **Vehicle**: 1 mL of distilled water For all experiments, odor exposure occurred in the home cage. 15 mL conical tubes contained filter paper wetted with 1 mL of working odorant solution. One odorant was tested at a time per cage. Mice were exposed to 2PE, lemon oil, or vehicle (water) odorant 8 hours/day for 15 consecutive days to examine the effects of chronic exposure or a single 30 minute exposure to explore acute exposure.

DS mice were exposed starting P18-P21. Mortality and seizure frequency were determined via continuous video monitoring and daily cage checks, and the severity of observed seizures was quantified using a modified Racine scale [13]. Surviving 2PE-exposed mice underwent an extended observational washout period to determine the long-term impact of odorant exposure on mortality (**Fig. S1A**).

Primed DBA mice underwent 15 days of 2PE, lemon, or vehicle exposure in their home cage. The day following exposure, an additional AGS was induced and classified by type (no response, wild-running, or clonic-tonic) and latency (time from tone onset to hind-limb extension). To explore acute exposure, DBA mice underwent 30 minutes of exposure to 2PE, lemon, or vehicle, followed immediately by induction of an AGS. 90-120 minutes after the seizure, mice were transcardially perfused and brains were collected for immunohistochemistry.

### 2.3. Videography

For videographic analysis of seizure severity in DS mice, group housed cages were monitored in the Vanderbilt University Medical Center’s Neurobehavioral Core. Cages were placed in an incubator with a 12-hour light/dark cycle, controlled temperature, and humidity. Cages were continuously recorded using infrared Raspberry Pi cameras to measure seizure frequency, severity, and duration. Seizure severity was determined using a modified Racine scale [13].

### 2.4. Immunohistochemistry

For histological analyses, primed DBAs were transcardially perfused with 1X PBS followed by 4% paraformaldehyde 90-120 minutes after an AGS. Coronal sections of the BNST were collected and used for c-Fos immunohistochemistry. Sections were blocked with 5% normal donkey serum solution for 1 hour at room temperature (RT) before overnight incubation in c-Fos primary antibody (AB190289, 1:4000) at 4°C. Sections were then incubated in a secondary antibody (A21245, 1:2000) at RT for 45 minutes before being mounted onto microscope slides with DAPI media. Fluorescent images were collected on a Nikon PRIMO microscope in the Vanderbilt University CISR core. Blinded experimenters quantified the number of c-Fos+ cells in the dorsal BNST using QuPath and STARDIST cell identification system [14,15].

### 2.5. Stereotaxic surgeries

Primed DBAs were deeply anesthetized with 1-3% vaporized isoflurane and secured in a Stoelting stereotaxic apparatus. Intracranial viral injections were achieved with a 5 uL Hamilton syringe (PN: 87908). For slice calcium imaging, mice were bilaterally injected with 300 nL of rAAV-hSyn-GCaMP6s-WPRE-hGH (BrainVTA, cat no. PT-0145) into the BNST (AP +0.18, ML +/- 0.90, DV -4.05) the week after audiogenic priming (P28-35). Slice calcium imaging was conducted 2-3 weeks after intracranial injections.

### 2.6. Acute Slice Preparation

Following 15 days of either 2PE, lemon, or vehicle odorant exposure, mice were induced to have an audiogenic seizure. The next day, acute brain slices were collected for slice calcium imaging. Mice were deeply anesthetized with isoflurane and decapitated, and brains were quickly removed and placed in an ice-cold sucrose-ACSF (in mM: 85 NaCl, 2.5 KCl, 1.25 NaH2PO4, 25 NaHCO3, 75 sucrose, 25 glucose, 0.01 DL-APV, 0.1 kynurenate, 0.5 Na L-ascorbate, 0.5 CaCl2, and 4 MgCl2). The sucrose-ACSF was continuously oxygenated with 95% O2/5% CO2. Coronal brain slices (300 μm) containing the BNST were sectioned using a vibratome (Leica VT1200S, Wetzlar, Germany).

Slices were then transferred to a holding chamber containing sucrose-ACSF warmed to 36°C and slowly returned to room temperature over 30 minutes. Sections were then transferred to room temperature oxygenated ACSF (in mM: 125 NaCl, 2.4 KCl, 1.2 NaH2PO4, 25 NaHCO3, 25 glucose, 2 CaCl2, and 1 MgCl2) and maintained for at least 30 minutes before recording.

Sections were transferred to a submerged recording chamber continuously perfused at 2.0 mL/min with oxygenated ACSF maintained at 34 ± 2°C. Neurons were identified using infrared differential interference contrast microscope (Slicescope II, Scientifica). This protocol has been previously utilized in our lab [6,26].

### 2.7. Slice calcium imaging

After 5 minutes of baseline recording of the dorsal BNST, the slice was electrically stimulated at 1Hz with intensity of 75uA by a monopolar glass electrode placed dorsal to the recording region and controlled by a SIU91 constant current isolator (Cygnus Tech) for 5 minutes. The entire 10-minute recordings were processed and individual fluorescent traces were identified with Suite2p [16]. Somas were detected and fluctuations in somatic fluorescence were normalized to changes in neuropil fluorescence, and photobleaching was corrected to generate dF/F traces (Fig. 4C). Custom MATLAB code was used to quantify the number of single-cell Ca2+ transients throughout the recording.

### 2.8. Statistical analysis

All data were analyzed using GraphPad Prism 11. Calcium Imaging data were analyzed using one-way or two-way ANOVAs with Tukey’s post-hoc comparisons when the ANOVA indicated significance. Survival data was analyzed via Kaplan-Meier analyses paired with Mantel-Cox logrank tests and Bonferroni’s post-hoc comparison. All p-values < 0.05 were considered significant (* = p<0.05, ** = p<0.01, *** = p<0.001, **** = p<0.0001).

## 3. Results

### 3.1. Chronic exposure to rose and lemon odor differentially impacts seizures and mortality in DS mice

To determine the effects of odorant exposure on mortality, DS mice underwent 15 days of exposure in their home cages (**Fig. 1A**). As DS mice display high rates of mortality - with roughly 50% dying by postnatal day 40 - odorant exposure was conducted between postnatal day 18 and 36 [17,18]. Rose (2PE) and lemon odor exposure produced divergent mortality outcomes. Lemon significantly increased mortality relative to vehicle (p=0.03), whereas the reduction with 2PE was not significant (**Fig. 1B**). However, survival trajectories differed following odor withdrawal, with mortality increasing sharply in the 2PE group but remaining relatively unchanged in vehicle-treated mice, resulting in a significant treatment-by-phase interaction across exposure and washout (p=0.003; **Fig. S1A**). Washout survival was not tracked in the lemon group, as the withdrawal phase was specifically designed to test the reversibility of 2PE protection and high mortality during lemon exposure (54.1%) left an underpowered surviving cohort. Interestingly, there were sex differences in survival. Female mice exposed to lemon odor exhibited significantly greater mortality than males exposed to lemon odor (**Fig. S2C**). This sex difference was not observed in mice exposed to either vehicle or 2PE (**Fig. S2A-B**).

**Fig. 1.**
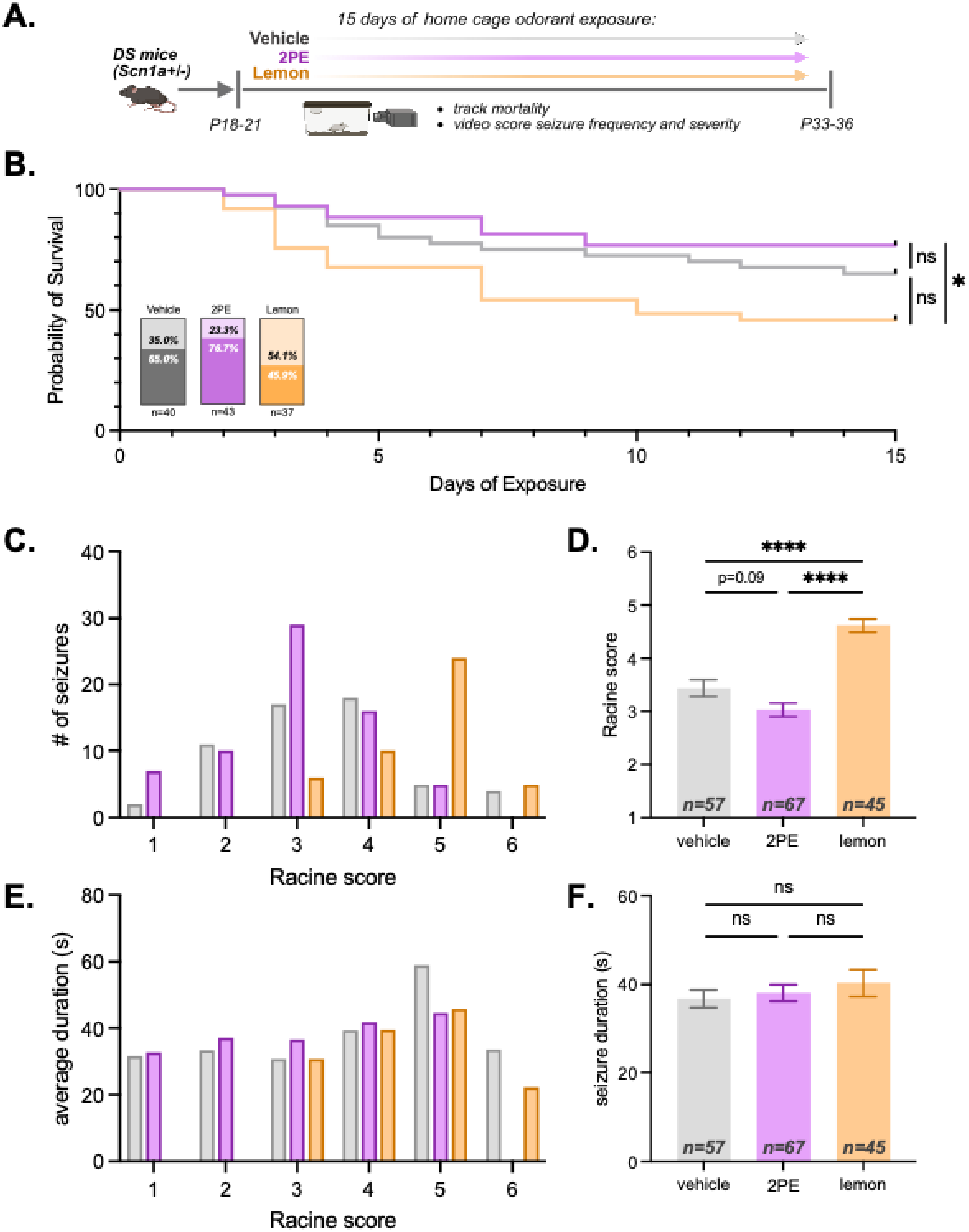
2PE and lemon odor exposure differentially influence seizure severity and mortality in DS mice. **(A)** Experimental timeline. DS mice underwent 15 consecutive days of odorant exposure in the home cage. During exposure, mice were monitored daily for mortality and cages were recorded to video score the severity of observed seizures. **(B)** Mortality plot displaying the survival probability of vehicle-exposed (grey, n=40), 2PE-exposed (purple, n=43), and lemon-exposed (orange, n=37) mice. (**C)** Frequency distribution of seizure severity defined by Racine score, displaying all observed seizures in vehicle-, 2PE-, and lemon-exposed mice. (**D**) Mean Racine score for each exposure group. (**E**) Distribution of seizure duration by Racine score. (**F**) Mean seizure duration for each exposure group. Sample sizes: n=37-43 mice/treatment (**B**) and 45-67 seizures/treatment (**C-F**). Mantel-Cox test with Bonferroni’s post-hoc comparison (**B**), one-way ANOVA with Tukey’s post-hoc comparison (**D, F**), ns = not significant, * = p<0.05, **** = p<0.0001.

To further characterize these differential effects on mortality, continuous home cage videography was conducted during the 15-day exposure and the severity of observed seizures were scored using a modified Dravet Racine scale [19]. Vehicle exposure resulted in a Racine score distribution that was roughly normal, with an average of about 3.5 (**Fig. 1C-D**). Similar to their modulation of mortality, exposure to 2PE and lemon odor opposingly altered seizure severity. Specifically, 2PE shifted the distribution toward less severe seizures, with a trend toward reduced mean severity (p=0.09), whereas lemon shifted the distribution toward more severe seizures and significantly increased mean severity (p<0.001; **Fig. 1C-D**). Neither odorant significantly altered seizure duration (**Fig. 1E-F**). Together, these findings demonstrate divergent effects of chronic odorant exposure on seizure severity and mortality, with lemon exacerbating both outcomes and 2PE showing exposure-dependent differences in survival.

### 3.2. Chronic exposure to lemon odor alters seizure severity in an audiogenic model

Having observed markedly different effects of rose and lemon odor in DS mice that display spontaneous seizures and high rates of early mortality, we next explored the effects of odorant exposure on seizure severity in the DBA/1J (DBA) audiogenic seizure (AGS) model [20,21].

AGS-primed DBAs underwent 15 days of exposure to either vehicle, rose, or lemon odorants in their home cages before AGSs were induced (**Fig. 2A**). AGSs typically progress from wild-running (WR) to convulsions, loss of posture, and tonic hindlimb extension. To characterize AGSs, latency (time in seconds from tone onset to hindlimb extension) and seizure severity were scored. As this stereotyped progression differs from the behaviors assessed by the Racine scale, mean seizure severity was quantified as the proportion of seizures that progressed to tonic hindlimb extension following a single attempt per mouse. Following chronic exposure, the proportion of severe clonic-tonic seizures was similar in vehicle- and 2PE-exposed mice (37.5% and 34.8%, respectively), but substantially greater in lemon-exposed mice (81.3%; **Fig. 2B**). Although priming establishes long-term audiogenic susceptibility [20–22], mice were challenged with only a single post-exposure acoustic stimulus after the chronic exposure rather than repeated trials, yielding a 37.5% clonic-tonic rate in vehicle controls (whereas repeated stimuli would be expected to approach the higher cumulative rates reported previously). This lower single-trial baseline may create a floor effect limiting detection of further seizure reduction by 2PE (30.4%), while underscoring the robust increase in clonic-tonic progression after chronic lemon exposure (81.3%). Chronic odorant exposure did not significantly affect seizure latency (**Fig. 2C**).

**Fig. 2.**
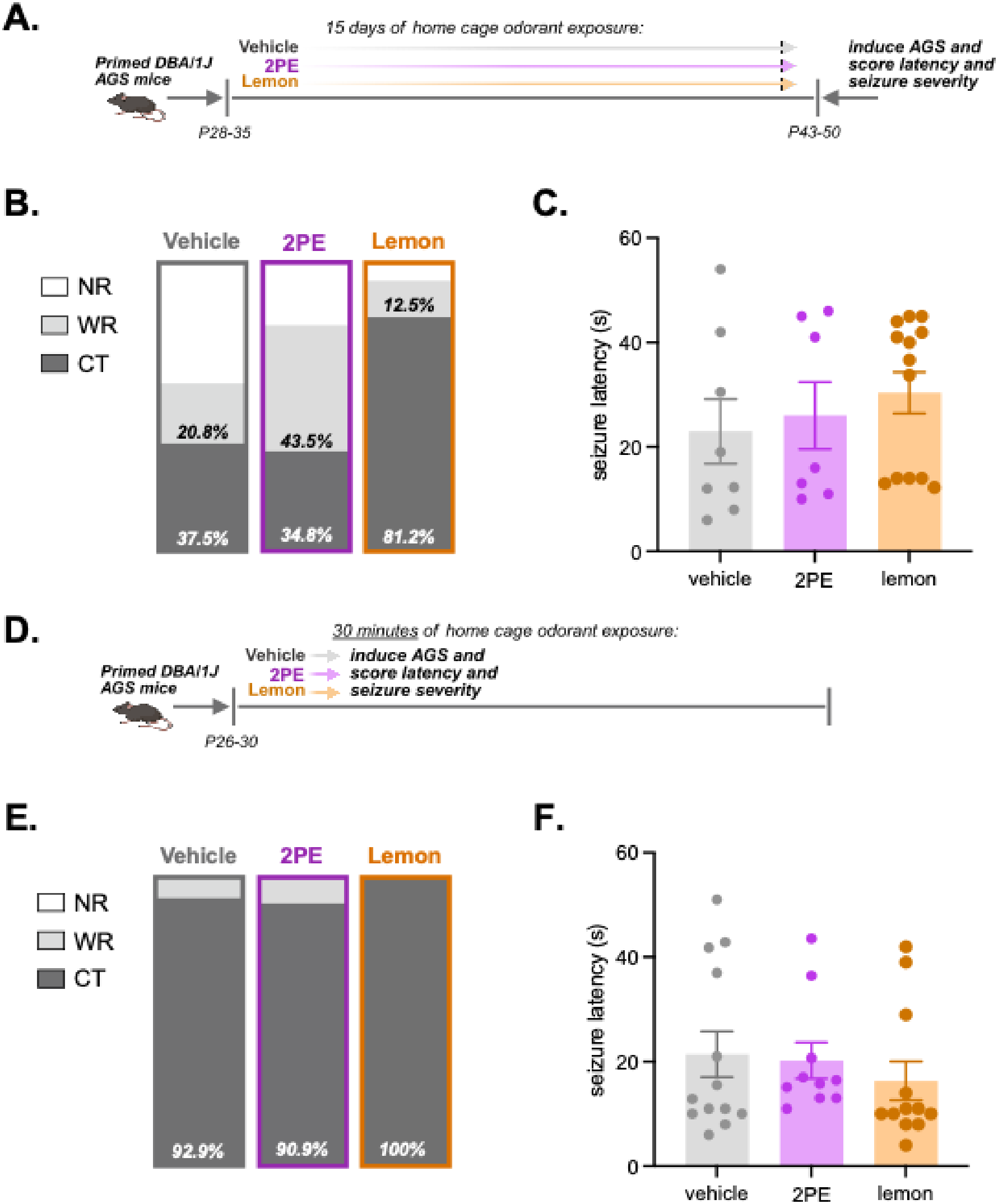
Chronic exposure to lemon odor alters seizure severity in an audiogenic model. **(A)** Experimental timeline. DBA mice underwent 15 consecutive days of home cage odorant exposure, starting the week after AGS priming. On the 16th day, AGS attempts were conducted and responses were scored. (**B, E**) The proportion of AGSs that were unresponsive to stimulation (NR), progressed only to wild-running (WR), or progressed to clonic-tonic with hindlimb extension (CT), in vehicle-, 2PE- and lemon-exposed mice. (**C, F**) AGS latency, as the time from AGS tone onset to hindlimb extension in CT seizures. (**D**) Another cohort of DBA mice underwent 30 minutes of home cage odorant exposure the week after AGS priming. Immediately after exposure, AGS attempts were conducted and responses were scored. Sample sizes: n=16-24 mice/treatment (**B**), n=7-13 seizures/treatment (**C**), n=12-14 mice/treatment (**E**), n=11-13 seizures/treatment (**F**).

To determine whether these effects required prolonged exposure, we also examined acute odorant exposure (**Fig. 2D**). Interestingly, acute exposure to rose or lemon odor did not significantly influence seizure severity or seizure latency in the AGS model (**Fig. 2E-F**), indicating that the effects of the odorants may depend on chronic, repeated exposures.

### 3.3. Exposure to rose and lemon odor differentially drives seizure-induced c-Fos expression in the BNST

Given the divergent effects of odorant exposure on seizure severity and mortality, we next investigated whether these effects were associated with altered regional activity. We focused on the bed nucleus of the stria terminalis (BNST) of the extended amygdala, as previous studies have demonstrated that 2PE suppresses stress-induced activation of BNST projections to the hypothalamus [11], the BNST receives direct inputs from the olfactory bulb and accessory olfactory bulb in rodents [23,24], and that inhibition of BNST synaptic transmission reduces seizure-induced mortality in DBA mice [6]. To determine whether odorant exposure alters BNST recruitment during seizures, we quantified AGS-induced c-Fos expression in DBA mice previously exposed to vehicle, 2PE, or lemon odor.

The effects of both chronic and acute exposure were explored (as done in **Fig. 2A, D**). Chronic exposure to lemon odor resulted in a trending increase in BNST c-Fos expression compared with vehicle (p=0.07), whereas 2PE exposure did not differ from vehicle (**Fig. 3A-B**). In contrast to the effects of chronic exposure, acute 2PE exposure was associated with greater AGS-induced c-Fos expression in the BNST compared with vehicle or lemon exposure (p<0.01, **Fig. 3C-D**). Thus, in addition to their differing effects on seizure severity, acute and chronic odorant exposure were associated with distinct patterns of seizure-associated BNST activity.

**Fig. 3.**
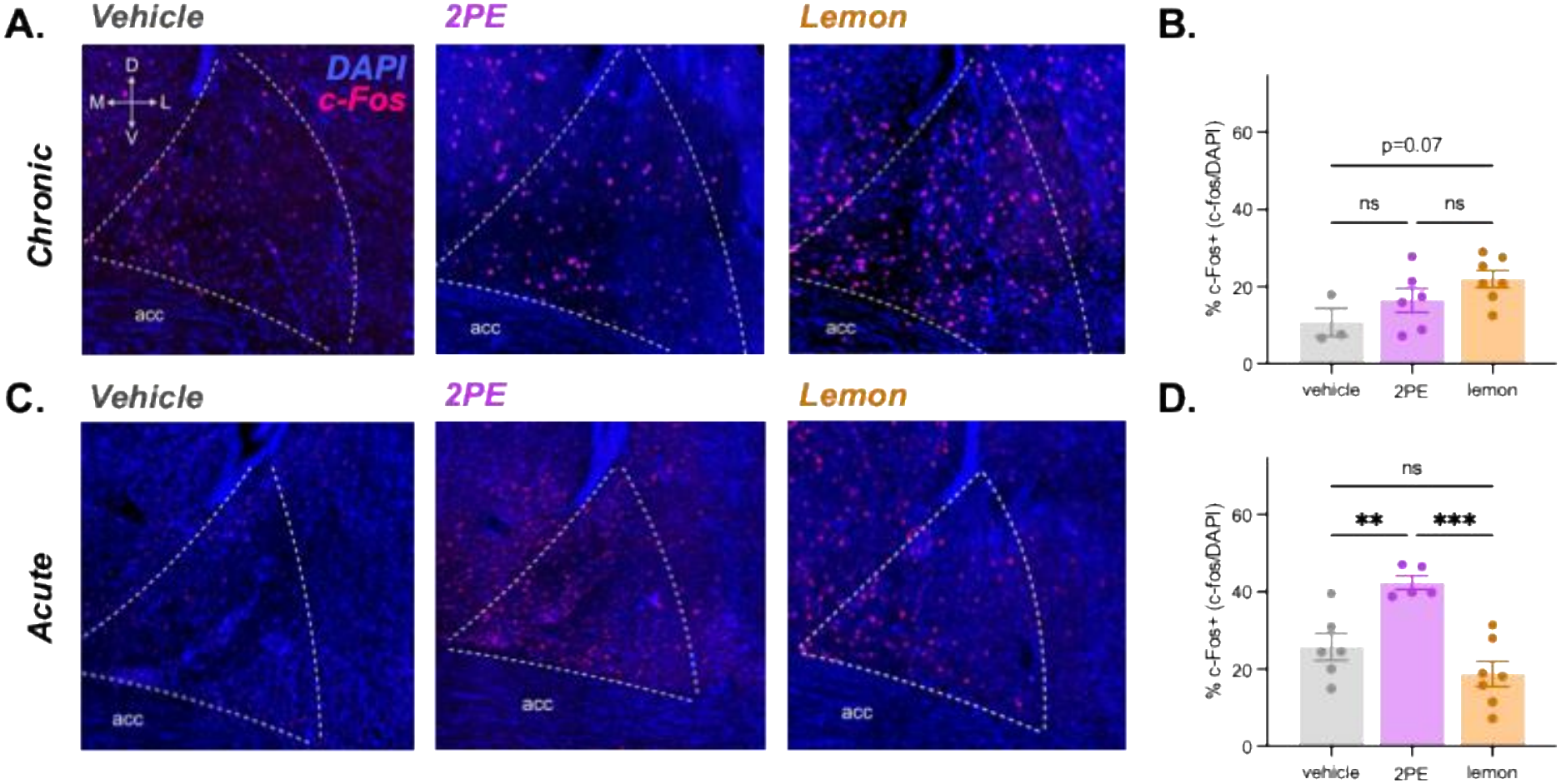
Exposure to rose and lemon odor differentially drive seizure-induced c-Fos expression in the BNST. (A, **C)** Representative images of c-Fos immunoreactivity in the dorsal BNST following AGSs in DBAs that underwent 15 days (chronic, **A**) or 30 minutes (acute, **C**) of odorant exposure. (**B, D**) Quantification of seizure-induced c-Fos expression (normalized to number of DAPI-positive cells) following chronic (**B**) and acute (**D**) odorant exposure. Sample sizes: n=3-7 mice/treatment (B), n=5-7 mice/treatment (D). One-way ANOVA, Tukey’s post-hoc comparison, ns = not significant, ** = p<0.01, *** = p<0.001.

Because c-Fos was quantified in animals matched for seizure severity (all AGSs progressed to tonic hindlimb extension), this shift cannot be attributed solely to seizure stage; rather, it suggests that the BNST population acutely recruited by 2PE adapts over 15 days, whereas chronic lemon exposure may sensitize a distinct subpopulation of BNST neurons during seizures, reflecting the divergent seizure severity phenotypes observed following chronic exposure.

### 3.4. Chronic exposure to rose and lemon odor alters ex vivo calcium responses to electrical stimulation

Our c-Fos findings suggest that odorant exposure alters seizure-associated activity within the BNST but provide limited insight into the underlying functional changes. To further characterize these effects, we performed *ex vivo* calcium imaging in BNST slices from DBA/1 mice following chronic exposure to vehicle, 2PE, or lemon odor. Slices were prepared 24 hours after AGS induction following 15 days of odorant exposure, and single-cell calcium (Ca^2+^) transients were quantified before and during electrical stimulation of the anterodorsal BNST (adBNST; **Fig. 4A-C**).

**Fig. 4.**
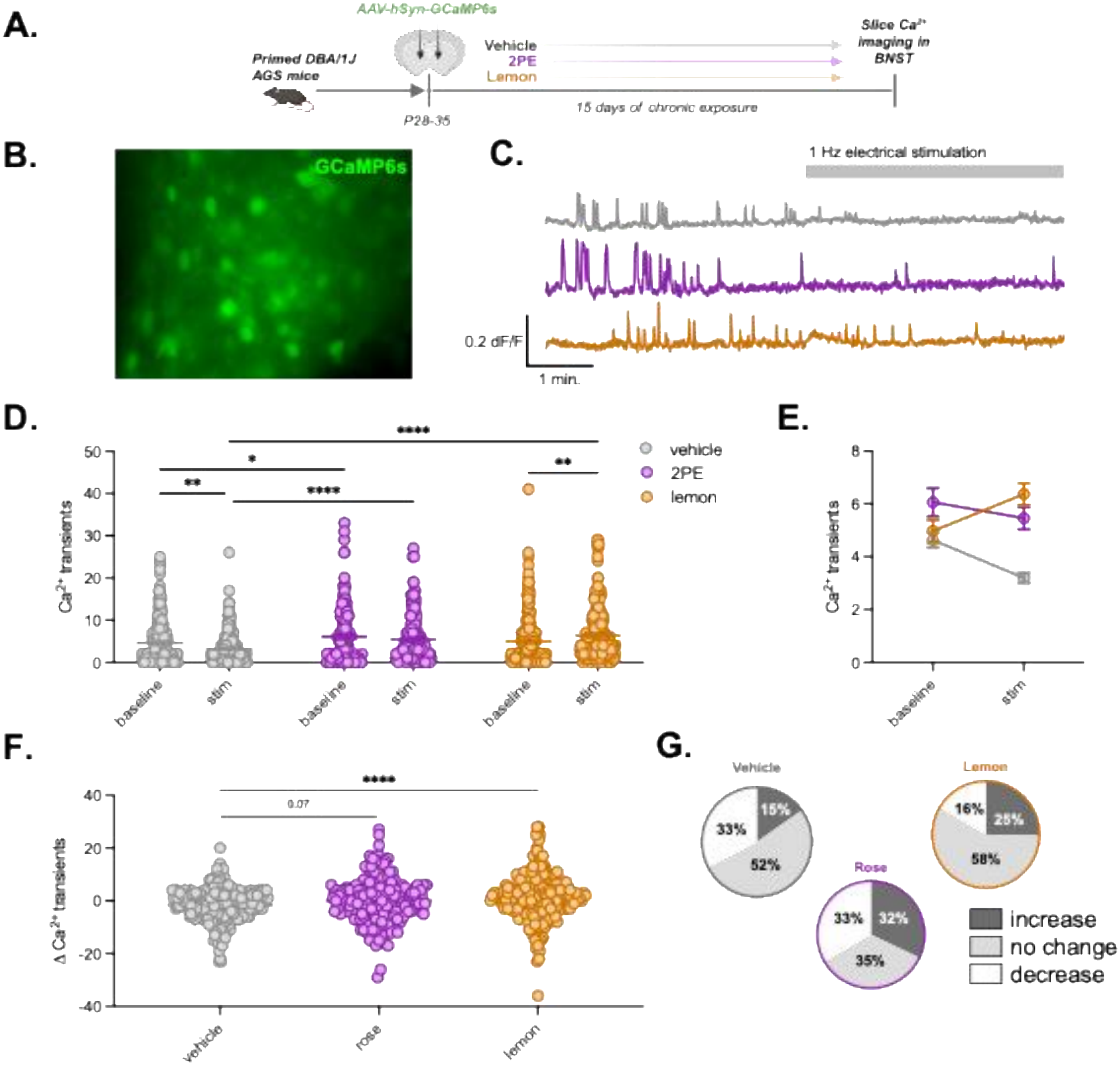
Chronic exposure to rose and lemon odor alter ex vivo calcium responses to electrical stimulation. **(A)** Experimental timeline. AGS-primed DBAs received bilateral intracranial injections of AAV-hSyn-GCaMP6s the week after priming. The following day, mice began 15 days of home cage odorant exposure. On the 16th day, AGSs were induced. Slice Ca^2+^ imaging was performed in the BNST of each mouse the day after their post-exposure AGS. (**B**) Representative image of the recording field of view in the dorsal BNST. (**C**) Representative single-cell Ca^2+^ traces (vehicle = grey, 2PE = purple, lemon = orange), presented as dF/F, including baseline transients and transients during 1 Hz electrical stimulation (grey bar). (**D**) Number of Ca^2+^ transients for each cell before (baseline) and during electrical stimulation (stim), divided by treatment group. (**E**) Population average (number of Ca^2+^ transients/cell) at baseline and during electrical stimulation, for each treatment group. (**F**) The raw change in number of Ca^2+^ transients for each cell (stimulation - baseline Ca^2+^ transients). (**G**) Pie charts depicting the proportion of cells within each treatment group that exhibited an increase, no change, or decrease in Ca^2+^ transients during electrical stimulation, relative to baseline Ca^2+^ transients. Sample sizes: n=309 cells/16 sections/7 mice (vehicle), n=162 cells/8 sections/3 mice (2PE), n=208 cells/6 sections/3 animals (lemon) (**D-G**). Two-way ANOVA (**D**) and one-way ANOVA (**F**), with Tukey’s post-hoc comparison. * = p<0.05, ** = p<0.01, **** = p<0.0001.

Compared to baseline, 1 Hz electrical stimulation resulted in distinct responses that differed across odorant (**Fig. 4D-F**). Specifically, stimulation drove a reduction in Ca^2+^ transients in sections from vehicle-exposed mice and an increase in sections from lemon-exposed mice (p<0.01), without significantly altering Ca^2+^ transients in sections from 2PE-exposed mice (**Fig. 4D-E**). Further, differences in baseline Ca^2+^ dynamics were observed. In particular, the number of baseline Ca^2+^ transients was significantly greater in sections from mice exposed to rose odor, compared to vehicle-exposed mice (p<0.05, **Fig. 4D**). Altogether, these observations indicate that prolonged exposure to distinct olfactory stimuli may yield long-lasting alterations of intrinsic signaling in the BNST that endure in slice preparations.

These observations indicate that prolonged exposure to 2PE versus lemon odor yields enduring modifications in BNST activity, producing differences in baseline activity and responses to electrical stimulation. Rather than uniformly increasing or decreasing neuronal activity, these odorants appear to differentially influence populations of BNST neurons, potentially underlying the divergent seizure severity and mortality phenotypes following chronic exposure.

## 4. Discussion

The convergence of olfactory input onto regions of the extended amygdala [25] - structures uniquely positioned to govern stress, arousal, and seizure-induced cardiorespiratory dysfunction [8] - raises the intriguing possibility that olfactory signals may directly shape epilepsy outcomes. Based on this rationale, we examined the effects of chronic odorant exposure in distinct mouse seizure models, finding that chronic exposure to rose (2PE) and lemon odorants produced divergent seizure outcomes. In Dravet syndrome (DS) mice, lemon exposure significantly increased both seizure severity and mortality, whereas 2PE produced a nonsignificant trend toward reduced seizure severity without significantly reducing overall mortality (**Fig. 1B-D**). However, mortality increased following withdrawal of 2PE, with a significant treatment-by-phase interaction across exposure and washout, suggesting that its effects on survival may depend on continued exposure (**Fig. S1A**). Similarly, in the DBA audiogenic seizure (AGS) model, chronic lemon exposure markedly increased the proportion of seizures progressing to tonic hindlimb extension, while 2PE had little effect compared with vehicle (**Fig. 2B**). Notably, acute odorant exposure did not reproduce these effects on AGS severity (**Fig. 2E**). These findings demonstrate that prolonged exposure to different odorants can alter seizure outcomes, with particularly pronounced adverse effects following chronic lemon exposure.

We next examined whether these effects were accompanied by changes in seizure-associated activation of the BNST. Our previous work demonstrated that convulsive seizures robustly activate the BNST - increasing c-Fos expression across both DS and DBA/1 mouse models [6,26] - and that disrupting BNST synaptic transmission reduces seizure-induced mortality in DBA mice [6]. Furthermore, Lee et al. (2022) showed that 2PE exposure suppresses stress-induced activation of BNST neurons projecting to the hypothalamus. Consistent with a role for this region in odorant-associated changes in seizure outcomes, we observed distinct patterns of seizure-associated BNST c-Fos expression following acute and chronic exposure.

Acute 2PE exposure increased BNST c-Fos expression, whereas chronic lemon exposure produced a trending increase that was not observed following chronic 2PE exposure (**Fig. 3A-D**). Complementary *ex vivo* calcium imaging within the BNST also revealed odorant-associated differences in baseline Ca^2+^ transients and responses to electrical stimulation (**Fig. 4D-F**).

These findings identify the BNST as a candidate region through which chronic odorant exposure may alter neural activity associated with seizure outcomes.

Odorant-dependent modulation of stress responses may contribute to the observed effects on seizure-related outcomes. Lee et al. (2022) found that 2PE attenuated hormonal responses to several stressors and suppressed stress-induced activation of BNST neurons. This demonstrates that odorant exposure can influence a defined stress-responsive circuit. Repeated engagement of such circuitry could alter physiological responses to seizures. This modulation could influence seizure frequency as stress can drive seizure activity in rodents and is a common seizure precipitant in patients [27].

Sleep is another factor that can exacerbate seizures as well as accelerate mortality in epileptic mice [28,29], and could be altered by odorant exposure. For instance, lemon inhalation prolongs natural sleep latency and shortens pentobarbital-induced sleep in rats, whereas rose prolongs pharmacologically induced sleep without significantly altering natural sleep [10]. BNST neurons regulate wakefulness, and stress-responsive BNST ensembles can influence both anxiety and sleep disruption [30,31]. Clinical neuroimaging further supports a role for the BNST in epilepsy-associated arousal dysfunction, as patients with temporal lobe epilepsy exhibit marked reductions in interictal BNST functional connectivity and decreased effective outflow to key subcortical arousal centers, such as the ventral tegmental area (VTA) [32]. Thus, chronic odorant exposure could alter sleep, arousal, or stress responses, facilitating more severe seizures and/or influencing postictal recovery, although our current study does not formally assess this possibility.

The cell-type heterogeneity of the BNST may help explain the modest shifts in population-level Ca^2+^ transients we observed. Distinct BNST pathways regulate separable behavioral and physiological outcomes, including respiration [33]. Expression of the calcium sensor in this study lacked cell-type specificity, and differing responses among distinct populations may become obscured in population averages. Several other limitations constrain our conclusions from this study. Stress modulation, sleep disruption, and altered respiratory recovery remain candidate explanations rather than demonstrated mediators as they were not directly explored in this study. Increased seizure severity and mortality occurred together but the experiments do not establish causality. In addition, the histological and calcium imaging measurements followed seizure induction, so they cannot separate effects of odorant exposure from effects of seizure experience or their interaction.

Despite these limitations, the combination of distinct but complementary seizure models, varied exposure paradigms, histology, and cellular physiology supports further investigation.

Future studies should combine these physiological measurements with cell-type- and projection-specific BNST recordings and manipulations. These findings identify chronic odorant exposure as an unexplored sensory and environmental modifier of seizure severity and mortality, with consequences beyond immediate odor presentation. Defining the contribution of odorant-responsive BNST circuits to these effects may reveal new targets for limiting severe seizures and seizure-related mortality.

## Acknowledgements

Research reported in this publication was supported by the National Institute of Neurological Disorders and Stroke (NINDS) of the National Institutes of Health (NIH), under Award Number R01NS133169-03, the Dravet Syndrome Foundation, and the Vanderbilt Kennedy Center Nicholas Hobbs Discovery Award. Videography was performed through the use of the Mouse Neurobehavior Core lab at Vanderbilt University. The Vanderbilt Neurobehavioral Core facility receives funding from the Vanderbilt Kennedy Center P50HD103537-05.

---

**Supplemental Fig. 1.**
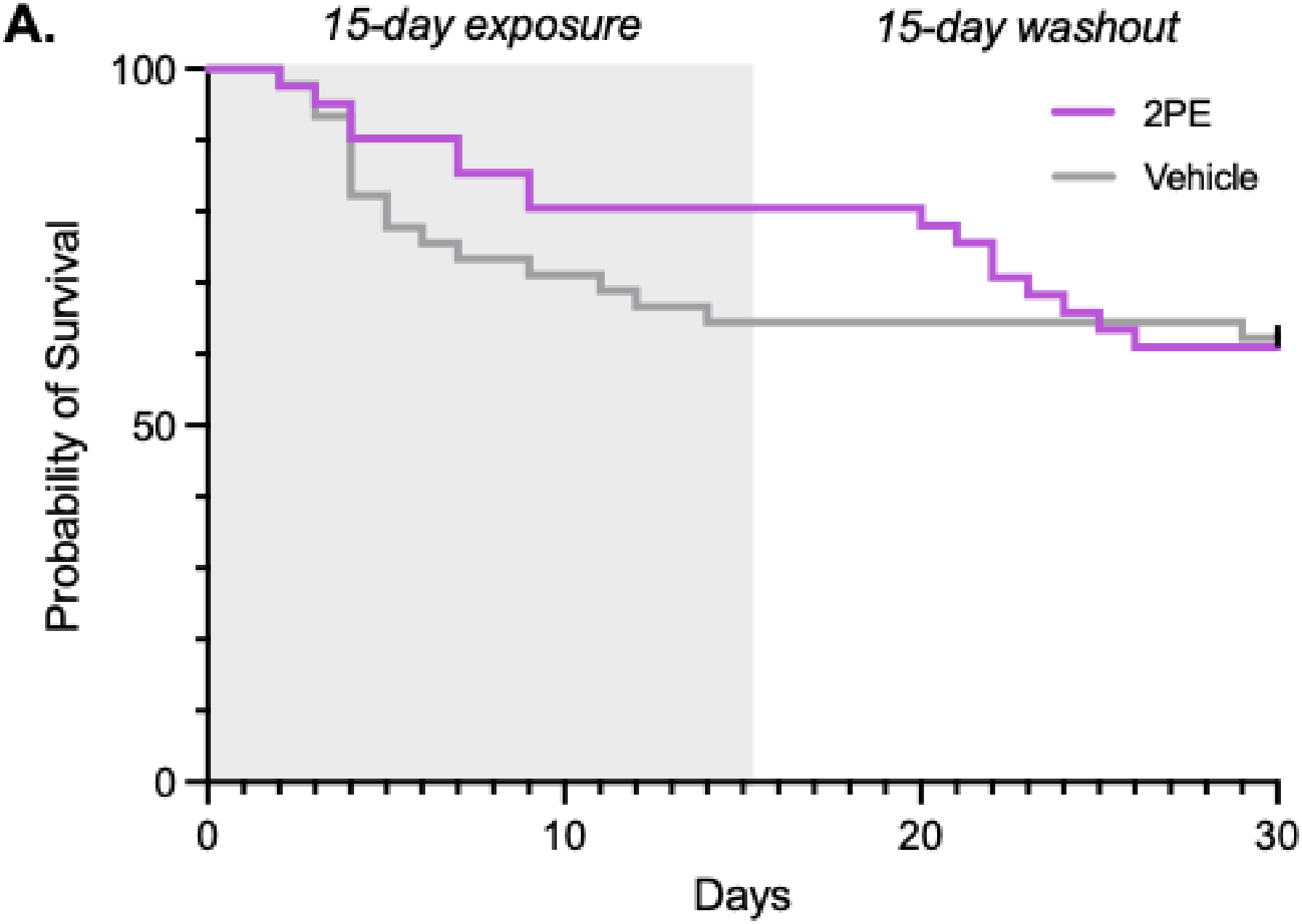
**Chronic exposure to 2PE is characterized by increased mortality in DS mice during washout**. (**A**) Curve comparison displaying probability of survival in DS mice during the 15 days of 2PE exposure and the subsequent 15 days of washout. Upon cessation of odorant exposure, a precipitous increase in mortality is observed. Treatment x phase interaction was assessed by likelihood-ratio testing in a Cox model with a time-varying treatment effect, p = 0.003.

**Supplemental Fig. 2.**
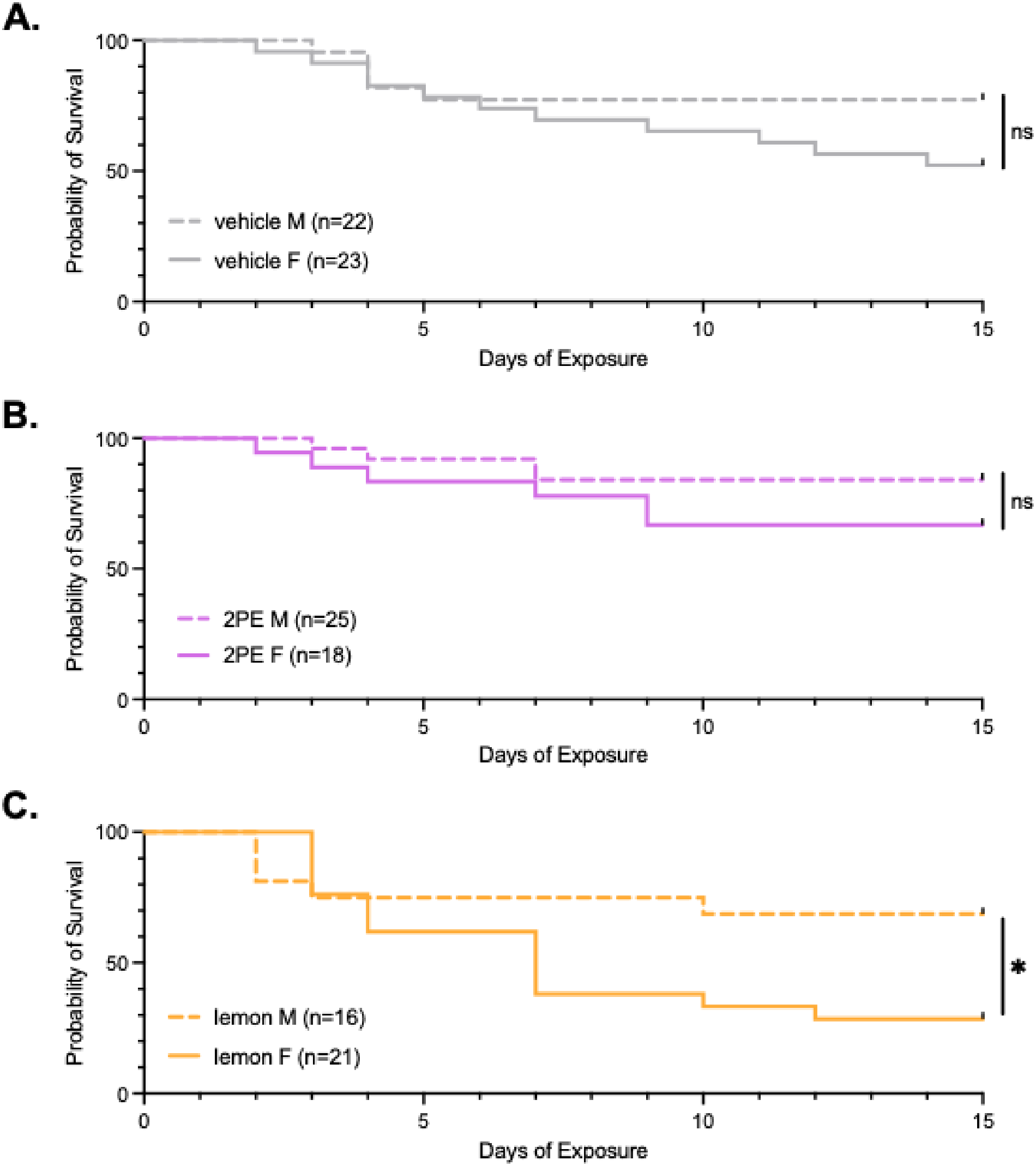
Sex differences in survival curves for DS mice. (**A-C**) Mortality curves for DS mice exposed to vehicle (**A**), 2PE (**B**), and lemon (**C**) odorant, divided into males and females. Mantel-Cox test with Bonferroni’s post-hoc comparison, ns = not significant, * = p<0.05.

